# Transcriptomic signatures of multiple insecticide resistance genes in a population of *Aedes aegypti,* arbovirus vector in Douala, Cameroon

**DOI:** 10.64898/2026.12.21.775730

**Authors:** Aurelie P. Yougang, Arnaud Tepa, Armel N. Tedjou, Theodel Wilson-Bahun, Basile Kamgang, Charles S. Wondji

## Abstract

**Background:** Insecticide resistance in *Aedes aegypti*, the primary vector of dengue, Zika, and chikungunya viruses, poses a growing threat to arbovirus control across Africa. Unfortunately, the underlying molecular mechanisms driving metabolic resistance remain poorly characterised in African populations.

**Methodology/principal findings:** Here, we established the transcriptional signature of pyrethroid resistance in an *Ae. aegypti* population from the city of Douala in Cameroon in Central Africa revealing key role for cytochrome P450s.RNAseq-based transcriptomic profiling of revealed significant overexpression of multiple gene families [fold change (FC ≥ 2, for R-S and C-S, FC ≥ 1.5 for R-C, FDR-adjusted P-value < 0.05)] including P450 genes (CYP6BB2, FC 3.2), ABC transporters (AAEL008635, FC 4.9), carboxylesterases (AAEL004341, FC 3.7), glucosyltransferases (AAEL003076, FC 4.6), and serine hydroxymethyltransferases (AAEL002510, FC 2.5) in resistant populations. Additionally, the analysis showed the differential expression of genes linked to cuticle remodelling. Notably, the transcript abundance of AAEL013515 (FC 4.1 was exceptionally high in permethrin-resistant mosquitoes, with read counts exceeding 45,000. Gene Ontology enrichment analysis highlighted biological process, as the most abundant category with regulation of cellular respiration (fold enrichment = 7.084, FDR = 1.35×10^-^¹³) and wing disc development (3.642, FDR = 2.47×10^-^⁶) as the most enriched terms. The second most enriched category was molecular function, with sterol esterase activity (fold enrichment = 3.764, P-value = 3.43×10^-^²) and carbohydrate binding (fold enrichment =1.843, P-value = 3.17×10^-^²) as dominant themes. Differential alternative splicing was detected in 22 genes, mostly in comparisons involving permethrin exposure. Significant SNPs in some key detoxification genes were detected as nearly fixed in resistant populations (87-100%) but rare in the susceptible strain (<25%). This study provides molecular evidence of complex resistance mechanisms in *Ae. aegypti* from Cameroon, driven by metabolic detoxification, transcriptional plasticity, alternative splicing, and potential structural adaptation.

**Conclusion/significance:** These findings emphasise the importance of developing molecular surveillance tools to support vector control strategies against arbovirus vectors in Cameroon, and furthermore in central Africa.

**Author summary:** Mosquitoes that transmit dengue, Zika, and chikungunya are becoming harder to control in Africa because they have developed resistance to the insecticides used against them. In this study we used RNA sequencing to examine the full set of genes that are switched on or off in resistant Aedes aegypti mosquitoes collected in Douala, Cameroon. We found that resistance is not driven by a single gene but by the coordinated activity of many different gene families. These include enzymes that break down insecticides, proteins that pump toxins out of cells, and structural proteins that strengthen the mosquito’s outer cuticle so that less insecticide can enter. We also detected changes in how genes are spliced and several DNA variants that are almost fixed in resistant mosquitoes but rare in susceptible ones. These results show that African *Aedes aegypti* populations rely on a complex, multi-layered strategy to survive insecticide exposure. Understanding these molecular signatures provides a foundation for designing better surveillance tools and more effective control strategies against arbovirus vectors in Cameroon and elsewhere in Africa.

## Introduction

Arboviral diseases such as dengue, chikungunya and Zika transmitted by the mosquito *Aedes aegypti* represent a burden in more than 100 countries (1). However, dengue remains the most dangerous, approximately half the world’s population is at risk with an estimated 100-400 million new infections reported each year, and the number of affected people has increased 30-fold in the last 50 years (2, 3). In Cameroon, the co-circulation of three dengue virus serotypes, DENV-1, DENV-2, and DENV-3, has been reported among febrile patients consulting hospitals in Douala (4).

The use of insecticide-based-control strategies is one of the essential tools in the global strategy for vector control (5). Unfortunately, the development of resistance to public health insecticides in vector populations is jeopardising the success of insecticide-based control. Insecticide resistance is driven mainly by two molecular mechanisms: the target-site and the metabolic resistance. Target site resistance is caused by mutations in target genes such as the acetylcholinesterase (*Ace-1*), the *GABA* receptor and the voltage-gated sodium channel (*VGSC*) which causes knockdown resistance (*kdr*). More than twelve *kdr* mutations in *VGSC* domains I - IV have been identified in *Ae. aegypti* around the world (6–8). Unfortunately, four of them have already been identified in Cameroon: F1534C, V410L and V1016I/G and have been found to be associated with pyrethroid resistance (9), which raises the existing threat to potential vector control strategies.

Metabolic resistance is due to enhanced detoxification of insecticides through increased enzymatic activity, sequestration or degradation (10). Key detoxification enzymes belong to three main gene families: cytochrome P450 monooxygenases (P450s), glutathione S-transferases (GSTs) and carboxylesterases (COEs) (11, 12). However, additional gene families, such as ATP-binding cassette (ABC) transporters, uridine diphosphate glycosyltransferase (UGTs), chemosensory proteins (CSP) may also be involved (12–14). Several genes from these different families have been found overexpressed in *Ae. aegypti* resistant populations across the world. The cytochrome P450s, CYP6BB2, CYP9J27, CYP9J26 and CYP9J28 were found overexpressed in Malaysia, the Cayman Islands and Cuba (15, 16). The epsilon GSTs GSTe7 and GSTe2 were overexpressed in Thailand (17, 18), while the carboxylesterase CCEAE3A was reported to be implicated to organophosphate resistance in Thailand (19), Guadeloupe (20) and Senegal (21). In Cameroon and more broadly across Africa, evidence of insecticide resistance in *Ae. aegypti* has largely been inferred from targeted quantitative Polymerase chain reaction (PCR)analyses of a limited set of candidate detoxification genes, including CYP9J10, CYP9M6, CYP9J28, CYP9J32, and GSTD4 (22–24).To date, comprehensive transcriptome-wide analyses linking gene expression patterns to insecticide resistance in African *Ae. aegypti* populations remain lacking. The present study addresses this gap by providing a global transcriptomic characterisation of resistance-associated genes. Here, we employed RNAseq-based transcriptional profiling of a multiple-resistant population of *Ae. aegypti* from Douala, a major port city in Cameroon, to identify the key genes driving pyrethroid and Dichlorodiphenyltrichloroethane (DDT) resistance in this arbovirus vector in Central Africa. The key resistance pathways were deciphered and candidate genetic variants associated with the resistance were detected.

## Results

### Quality control and mapping metrics

RNA sequencing yielded between 56.5 and 301.4 million reads per sample, with a median read count of 76.6 million (S1 Table). On average, 85.24% of reads aligned to the *Ae. aegypti* reference genome, with alignment rates ranging from 46.80% to 94.80%. Notably, most samples exhibited high alignment efficiency (>89%), except for Dla.Per5, Dla.DDT6 and Dla.Ctrl2, which showed reduced mapping rates (46.80%, 63.00% and 73.70%, respectively), potentially reflecting sample-specific quality. Duplication rates varied across samples, ranging from 20.10% to 42.60%, with a higher level of duplication observed in samples with extreme read counts (e.g., Dla.Per6). Only sequences with high mapping quality were retained for normalisation and downstream analyses, ensuring comprehensive representation of transcriptomic variation across samples.

### Differentially expressed genes

Exploratory data analysis was performed using Principal Component Analysis (PCA) on log-transformed data (Fig. 1a). The distribution revealed a strong separation between the susceptible Benin strain samples and the other experimental groups. The DDT resistant mosquitoes showed high similarity to the unexposed ones in terms of gene expression levels within the field strains. Figures 1b and 1c show Venn diagrams of differentially expressed genes (DEGs) across three pairwise comparisons: exposed survivors vs. reference strain (R-S), exposed survivors vs. control (R-C), and control vs. reference strain (C-S). For permethrin (Fig. 1b), a substantial number of DEGs were shared between R-S and R-C comparisons (1076 up and 1180 down-regulated genes respectively), while for DDT (Fig. 1c), fewer overlaps were observed, reinforcing the PCA observation of minimal transcriptional divergence between exposed and unexposed field strains.

**Figure 1.**
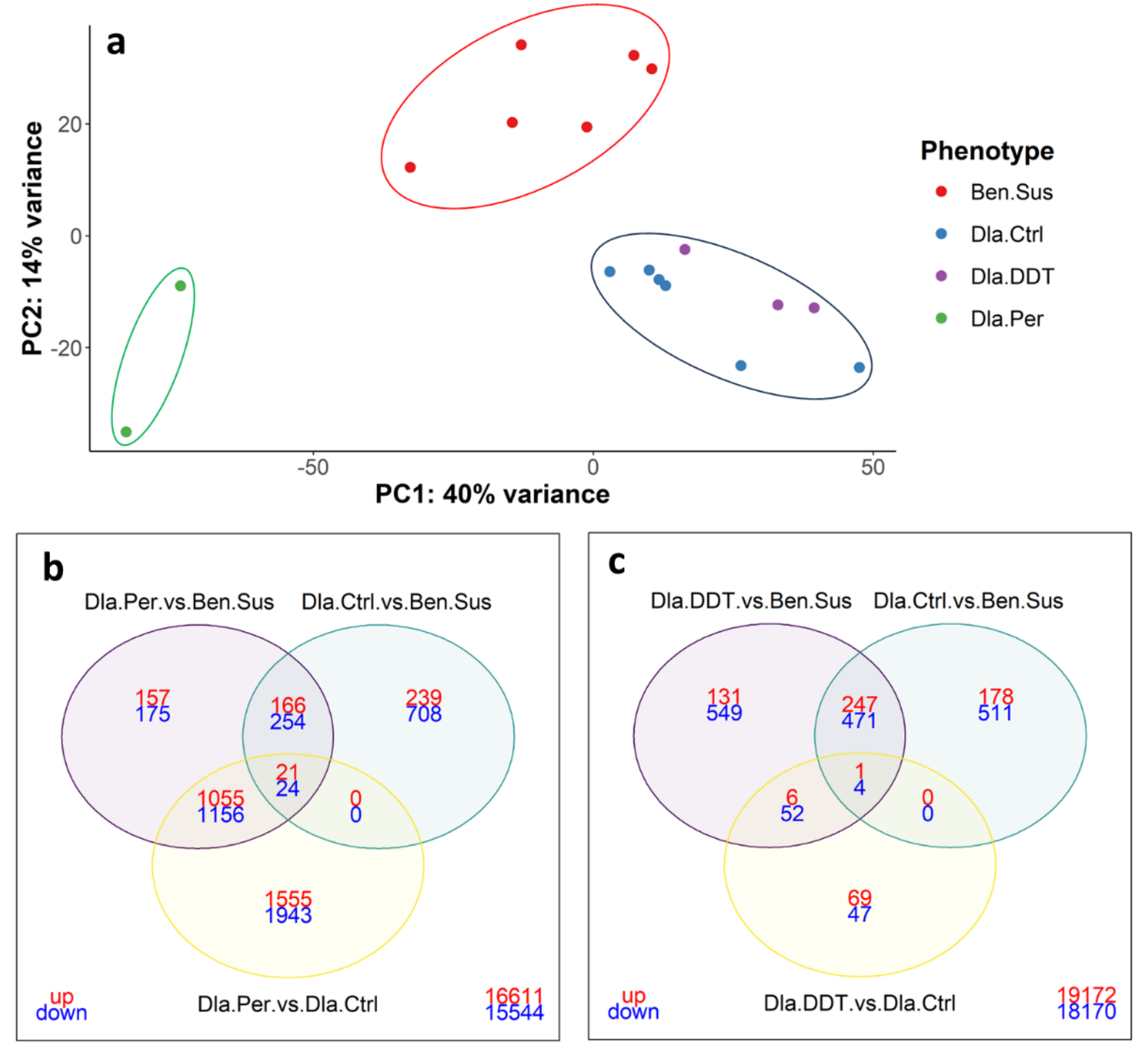
Transcriptomic Patterns and Resistance-Associated Gene Expression in Aedes aegypti. (A) Principal Component Analysis (PCA) of Aedes aegypti samples, colored by insecticide exposure status. Sample IDs were annotated to highlight clustering patterns. (B) Venn diagram showing the number of differentially expressed genes in R-S, R-C, and C-S comparisons, potentially associated with permethrin resistance. (C) Venn diagram showing the number of differentially expressed genes in R-S, R-C, and C-S comparisons, potentially associated with DDT resistance. In B and C, red and blue numbers are up- and down-regulated genes, respectively; the figures at the bottom right of each panel are the genes not differentially expressed in that direction.

### Differential expression of candidate resistance genes associated with permethrin resistance

Differential expression analysis identified a broad and diverse set of candidate genes associated with permethrin resistance, with distinct expression patterns across the three contrasts (R-S, C-S and R-C) (Table 1). Overall, most differentially expressed genes were associated with comparisons involving resistant mosquitoes (R-S and/or R-C), while a smaller subset also showed responsiveness to permethrin exposure in the susceptible background (C-S) (Figure 1b).

**Table 1.**
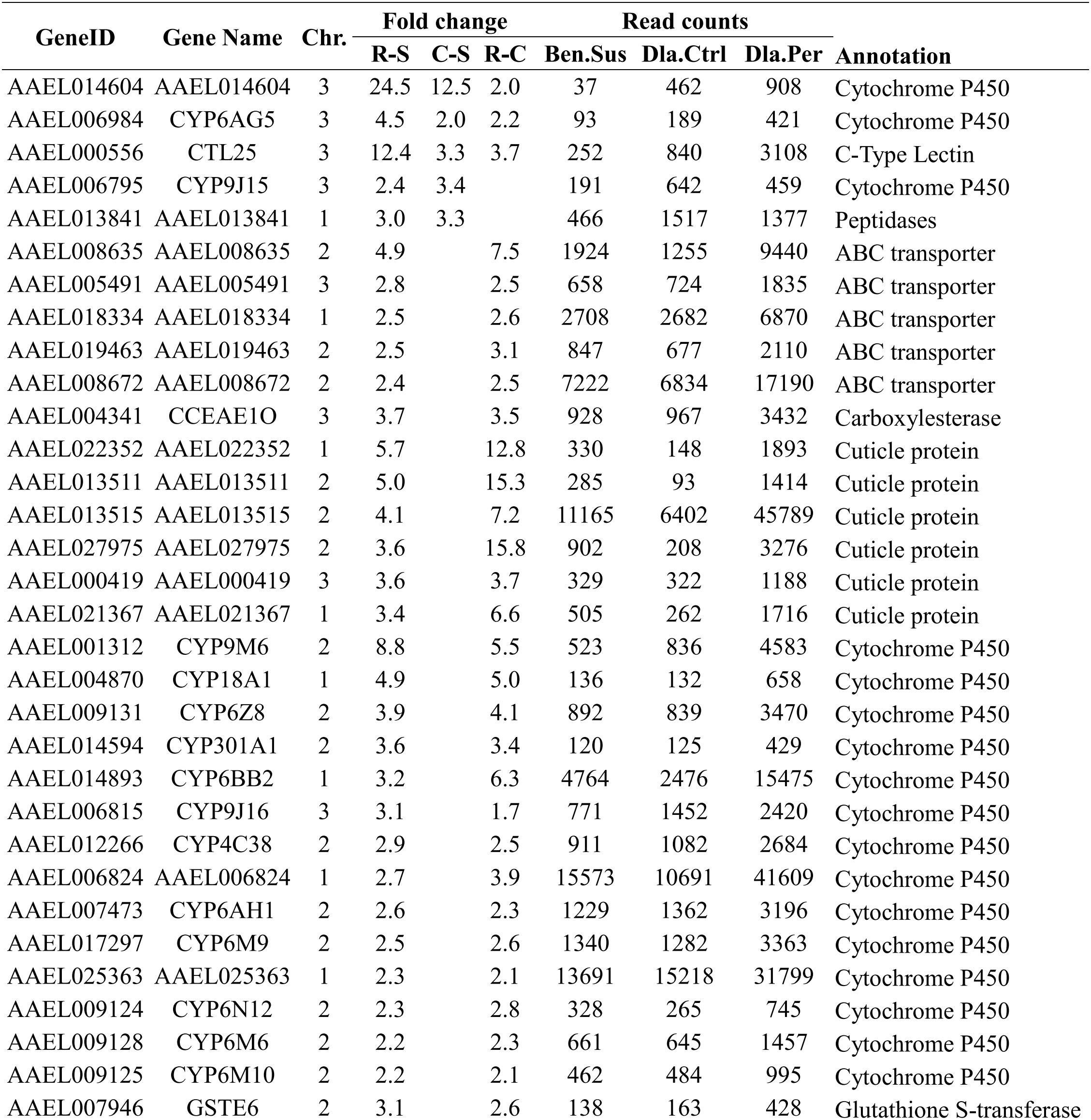
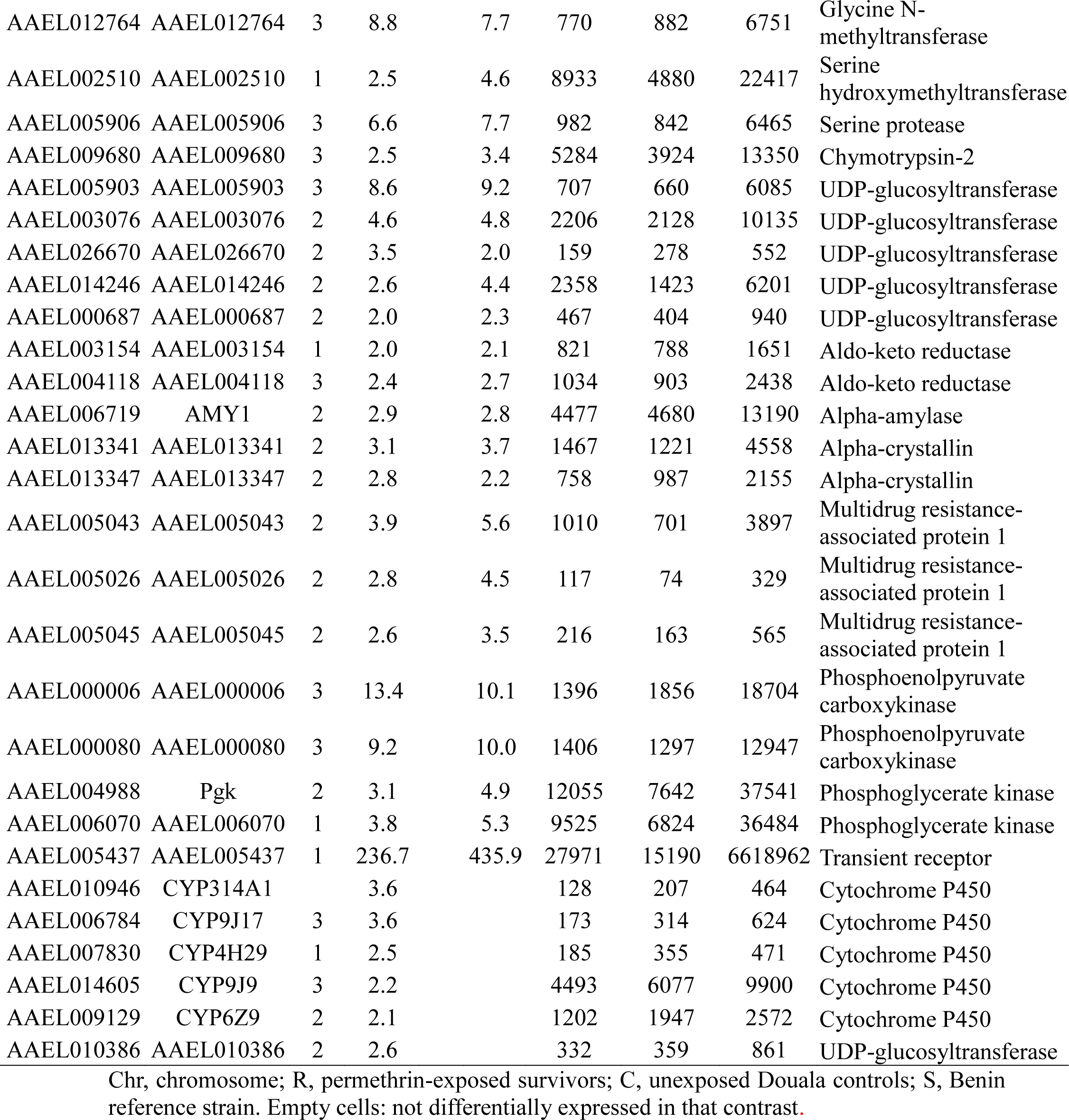
Differential expression of candidate resistance genes associated with permethrin resistance in *Aedes aegypti*.

| **GeneID** | **Gene Name** | **Chr.** | **Fold change** |  |  | **Read counts** |  |  |  |
|  |  |  | **R-S** | **C-S** | **R-C** | **Ben.Sus** | **Dla.Ctrl** | **Dla.Per** | **Annotation** |
|---|---|---|---|---|---|---|---|---|---|
| AAEL014604 | AAEL014604 | 3 | 24.5 | 12.5 | 2.0 | 37 | 462 | 908 | Cytochrome P450 |
| AAEL006984 | CYP6AG5 | 3 | 4.5 | 2.0 | 2.2 | 93 | 189 | 421 | Cytochrome P450 |
| AAEL000556 | CTL25 | 3 | 12.4 | 3.3 | 3.7 | 252 | 840 | 3108 | C-Type Lectin |
| AAEL006795 | CYP9J15 | 3 | 2.4 | 3.4 |  | 191 | 642 | 459 | Cytochrome P450 |
| AAEL013841 | AAEL013841 | 1 | 3.0 | 3.3 |  | 466 | 1517 | 1377 | Peptidases |
| AAEL008635 | AAEL008635 | 2 | 4.9 |  | 7.5 | 1924 | 1255 | 9440 | ABC transporter |
| AAEL005491 | AAEL005491 | 3 | 2.8 |  | 2.5 | 658 | 724 | 1835 | ABC transporter |
| AAEL018334 | AAEL018334 | 1 | 2.5 |  | 2.6 | 2708 | 2682 | 6870 | ABC transporter |
| AAEL019463 | AAEL019463 | 2 | 2.5 |  | 3.1 | 847 | 677 | 2110 | ABC transporter |
| AAEL008672 | AAEL008672 | 2 | 2.4 |  | 2.5 | 7222 | 6834 | 17190 | ABC transporter |
| AAEL004341 | CCEAE1O | 3 | 3.7 |  | 3.5 | 928 | 967 | 3432 | Carboxylesterase |
| AAEL022352 | AAEL022352 | 1 | 5.7 |  | 12.8 | 330 | 148 | 1893 | Cuticle protein |
| AAEL013511 | AAEL013511 | 2 | 5.0 |  | 15.3 | 285 | 93 | 1414 | Cuticle protein |
| AAEL013515 | AAEL013515 | 2 | 4.1 |  | 7.2 | 11165 | 6402 | 45789 | Cuticle protein |
| AAEL027975 | AAEL027975 | 2 | 3.6 |  | 15.8 | 902 | 208 | 3276 | Cuticle protein |
| AAEL000419 | AAEL000419 | 3 | 3.6 |  | 3.7 | 329 | 322 | 1188 | Cuticle protein |
| AAEL021367 | AAEL021367 | 1 | 3.4 |  | 6.6 | 505 | 262 | 1716 | Cuticle protein |
| AAEL001312 | CYP9M6 | 2 | 8.8 |  | 5.5 | 523 | 836 | 4583 | Cytochrome P450 |
| AAEL004870 | CYP18A1 | 1 | 4.9 |  | 5.0 | 136 | 132 | 658 | Cytochrome P450 |
| AAEL009131 | CYP6Z8 | 2 | 3.9 |  | 4.1 | 892 | 839 | 3470 | Cytochrome P450 |
| AAEL014594 | CYP301A1 | 2 | 3.6 |  | 3.4 | 120 | 125 | 429 | Cytochrome P450 |
| AAEL014893 | CYP6BB2 | 1 | 3.2 |  | 6.3 | 4764 | 2476 | 15475 | Cytochrome P450 |
| AAEL006815 | CYP9J16 | 3 | 3.1 |  | 1.7 | 771 | 1452 | 2420 | Cytochrome P450 |
| AAEL012266 | CYP4C38 | 2 | 2.9 |  | 2.5 | 911 | 1082 | 2684 | Cytochrome P450 |
| AAEL006824 | AAEL006824 | 1 | 2.7 |  | 3.9 | 15573 | 10691 | 41609 | Cytochrome P450 |
| AAEL007473 | CYP6AH1 | 2 | 2.6 |  | 2.3 | 1229 | 1362 | 3196 | Cytochrome P450 |
| AAEL017297 | CYP6M9 | 2 | 2.5 |  | 2.6 | 1340 | 1282 | 3363 | Cytochrome P450 |
| AAEL025363 | AAEL025363 | 1 | 2.3 |  | 2.1 | 13691 | 15218 | 31799 | Cytochrome P450 |
| AAEL009124 | CYP6N12 | 2 | 2.3 |  | 2.8 | 328 | 265 | 745 | Cytochrome P450 |
| AAEL009128 | CYP6M6 | 2 | 2.2 |  | 2.3 | 661 | 645 | 1457 | Cytochrome P450 |
| AAEL009125 | CYP6M10 | 2 | 2.2 |  | 2.1 | 462 | 484 | 995 | Cytochrome P450 |
| AAEL007946 | GSTE6 | 2 | 3.1 |  | 2.6 | 138 | 163 | 428 | Glutathione S-transferase |
| AAEL012764 | AAEL012764 | 3 | 8.8 |  | 7.7 | 770 | 882 | 6751 | Glycine N-methyltransferase |
| AAEL002510 | AAEL002510 | 1 | 2.5 |  | 4.6 | 8933 | 4880 | 22417 | Serine hydroxymethyltransferase |
| AAEL005906 | AAEL005906 | 3 | 6.6 |  | 7.7 | 982 | 842 | 6465 | Serine protease |
| AAEL009680 | AAEL009680 | 3 | 2.5 |  | 3.4 | 5284 | 3924 | 13350 | Chymotrypsin-2 |
| AAEL005903 | AAEL005903 | 3 | 8.6 |  | 9.2 | 707 | 660 | 6085 | UDP-glucosyltransferase |
| AAEL003076 | AAEL003076 | 2 | 4.6 |  | 4.8 | 2206 | 2128 | 10135 | UDP-glucosyltransferase |
| AAEL026670 | AAEL026670 | 2 | 3.5 |  | 2.0 | 159 | 278 | 552 | UDP-glucosyltransferase |
| AAEL014246 | AAEL014246 | 2 | 2.6 |  | 4.4 | 2358 | 1423 | 6201 | UDP-glucosyltransferase |
| AAEL000687 | AAEL000687 | 2 | 2.0 |  | 2.3 | 467 | 404 | 940 | UDP-glucosyltransferase |
| AAEL003154 | AAEL003154 | 1 | 2.0 |  | 2.1 | 821 | 788 | 1651 | Aldo-keto reductase |
| AAEL004118 | AAEL004118 | 3 | 2.4 |  | 2.7 | 1034 | 903 | 2438 | Aldo-keto reductase |
| AAEL006719 | AMY1 | 2 | 2.9 |  | 2.8 | 4477 | 4680 | 13190 | Alpha-amylase |
| AAEL013341 | AAEL013341 | 2 | 3.1 |  | 3.7 | 1467 | 1221 | 4558 | Alpha-crystallin |
| AAEL013347 | AAEL013347 | 2 | 2.8 |  | 2.2 | 758 | 987 | 2155 | Alpha-crystallin |
| AAEL005043 | AAEL005043 | 2 | 3.9 |  | 5.6 | 1010 | 701 | 3897 | Multidrug resistance-associated protein 1 |
| AAEL005026 | AAEL005026 | 2 | 2.8 |  | 4.5 | 117 | 74 | 329 | Multidrug resistance-associated protein 1 |
| AAEL005045 | AAEL005045 | 2 | 2.6 |  | 3.5 | 216 | 163 | 565 | Multidrug resistance-associated protein 1 |
| AAEL000006 | AAEL000006 | 3 | 13.4 |  | 10.1 | 1396 | 1856 | 18704 | Phosphoenolpyruvate carboxykinase |
| AAEL000080 | AAEL000080 | 3 | 9.2 |  | 10.0 | 1406 | 1297 | 12947 | Phosphoenolpyruvate carboxykinase |
| AAEL004988 | Pgk | 2 | 3.1 |  | 4.9 | 12055 | 7642 | 37541 | Phosphoglycerate kinase |
| AAEL006070 | AAEL006070 | 1 | 3.8 |  | 5.3 | 9525 | 6824 | 36484 | Phosphoglycerate kinase |
| AAEL005437 | AAEL005437 | 1 | 236.7 |  | 435.9 | 27971 | 15190 | 6618962 | Transient receptor |
| AAEL010946 | CYP314A1 |  | 3.6 |  |  | 128 | 207 | 464 | Cytochrome P450 |
| AAEL006784 | CYP9J17 | 3 | 3.6 |  |  | 173 | 314 | 624 | Cytochrome P450 |
| AAEL007830 | CYP4H29 | 1 | 2.5 |  |  | 185 | 355 | 471 | Cytochrome P450 |
| AAEL014605 | CYP9J9 | 3 | 2.2 |  |  | 4493 | 6077 | 9900 | Cytochrome P450 |
| AAEL009129 | CYP6Z9 | 2 | 2.1 |  |  | 1202 | 1947 | 2572 | Cytochrome P450 |
| AAEL010386 | AAEL010386 | 2 | 2.6 |  |  | 332 | 359 | 861 | UDP-glucosyltransferase |

Chr, chromosome; R, permethrin-exposed survivors; C, unexposed Douala controls; S, Benin reference strain. Empty cells: not differentially expressed in that contrast.

**Table 2.** Differential expression of candidate resistance genes associated to DDT resistance in *Aedes aegypti*.

| **GeneID** | **Gene Name** | **Chr.** | **Fold change** |  |  | **Read counts** |  |  | **Annotation** |
|  |  |  | **R-S** | **C-S** | **R-C** | **Ben.Sus** | **Dla.Ctrl** | **Dla.DDT** |  |
|---|---|---|---|---|---|---|---|---|---|
| AAEL008602 | AAEL008602 | 2 | 4.55 | 2.91 | 1.56 | 307 | 892 | 1396 | Zinc finger protein |
| AAEL000904 | AAEL000904 | 3 | 2.59 | 2.30 |  | 331 | 763 | 858 | Carboxylic ester hydrolase |
| AAEL020026 | AAEL020026 |  | 2.84 | 2.65 |  | 181 | 480 | 515 | Carboxypeptidase |
| AAEL014618 | AAEL014618 | 3 | 10.06 | 11.11 |  | 22 | 239 | 217 | Cytochrome P450 |
| AAEL014604 | AAEL014604 | 3 | 9.12 | 12.47 |  | 37 | 462 | 337 | Cytochrome P450 |
| AAEL014619 | CYP9J22 | 3 | 3.78 | 3.19 |  | 164 | 524 | 621 | Cytochrome P450 |
| AAEL008889 | CYP6AL1 | 2 | 2.56 | 3.00 |  | 55 | 164 | 140 | Cytochrome P450 |
| AAEL018020 | AAEL018020 | 3 | 2.77 | 2.99 |  | 520 | 1556 | 1444 | Zinc finger protein |
| AAEL024259 | AAEL024259 | 2 | 2.76 | 2.33 |  | 405 | 944 | 1119 | Zinc finger protein |
| AAEL026244 | AAEL026244 | 2 | 2.67 | 2.18 |  | 187 | 408 | 500 | Zinc finger protein |
| AAEL000556 | CTL25 | 3 | 5.29 | 3.34 |  | 252 | 840 | 1332 | C-Type Lectin |
| AAEL004341 | CCEAE1O | 3 | 2.63 |  | 2.52 | 928 | 967 | 2438 | Carboxylesterase |
| AAEL013554 | CYP4J14 | 2 | 3.41 |  | 2.32 | 44 | 65 | 150 | Cytochrome P450 |
| AAEL020470 | AAEL020470 | 1 | 2.89 |  | 2.65 | 208 | 227 | 602 | Serine protease |
| AAEL010946 | CYP314A1 |  | 3.44 |  |  | 128 | 207 | 440 | Cytochrome P450 |
| AAEL002633 | CYP9J31 | 2 | 2.81 |  |  | 158 | 307 | 442 | Cytochrome P450 |
| AAEL014830 | AAEL014830 | 2 | 2.34 |  |  | 906 | 977 | 2117 | Cytochrome P450 |
| AAEL006344 | AAEL006344 | 3 | 2.83 |  |  | 149 | 226 | 421 | Sulfotransferase |
| AAEL000546 | AAEL000546 | 3 | 2.07 |  |  | 404 | 578 | 839 | Carboxylic ester hydrolase |

Chr, Chromosome, R, DDT-exposed survivors; C, unexposed Douala controls; S, Benin reference strain. Empty cells: not differentially expressed in that contrast.

Only a limited number of genes were differentially expressed across all three contrasts, suggesting a combination of constitutive resistance and exposure-induced regulation. Among these, AAEL014604, encoding a cytochrome P450, showed the strongest and most consistent signal, with very high fold changes in R-S (24.5) and C-S (12.5), and remaining differentially expressed in R-C (2.0). This gene also exhibited a marked increase in read counts following exposure, indicating both elevated basal expression in resistant mosquitoes and further induction by permethrin. CYP6AG5 (AAEL006984) was also differentially expressed in all three contrasts, with moderate but consistent fold changes (4.5 in R-S, 2.0 in C-S and 2.2 in R-C), supporting a potential role in both resistance-associated metabolism and exposure-driven responses. In addition, CTL25 (AAEL000556), encoding a C-type lectin, showed strong overexpression in R-S (12.4) and remained differentially expressed in both C-S (3.3) and R-C (3.7), together with substantially increased transcript abundance following exposure, suggesting involvement in stress response processes linked to insecticide resistance.

A small group of genes was differentially expressed in R-S and C-S but not in R-C, indicating suggesting constitutive differences in expression associated with the Douala field population rather than resistance status. This group included CYP9J15 (AAEL006795), which showed fold changes of 2.4 in R-S and 3.4 in C-S, and AAEL013841, encoding a peptidase, with comparable upregulation in these two contrasts.

The majority of candidate genes were differentially expressed in R-S and R-C, but not in C-S, highlighting resistance-associated expression patterns that were further amplified upon exposure. This group was strongly enriched in cuticle protein genes, including AAEL022352, AAEL013511, AAEL013515, AAEL027975, AAEL000419 and AAEL021367, several of which showed very high fold changes in R-C (up to 15.8). Notably, AAEL013515 reached exceptionally high transcript abundance in exposed resistant mosquitoes, with read counts exceeding 45,000, supporting a contribution of cuticle remodelling and reduced insecticide penetration in permethrin resistance.

Multiple cytochrome P450 genes followed a similar resistance-associated pattern, including CYP9M6, CYP6Z8, CYP6BB2, CYP301A1, CYP4C38, and several CYP6 and CYP9 family members (Fig. 2A and 2B). CYP9M6 (AAEL001312) showed strong overexpression in R-S (8.8) and R-C (5.5), while CYP6BB2 (AAEL014893) displayed a fold change of 3.2 in R-S and 6.3 in R-C together with very high transcript abundance in exposed mosquitoes, consistent with an important role in metabolic detoxification. In contrast, CYP9J16 (AAEL006815) was differentially expressed mainly in R-S (3.1) and showed only a modest change in R-C (1.7), indicating that its overexpression is primarily associated with the resistant background rather than strong induction by exposure.

**Figure 2.**
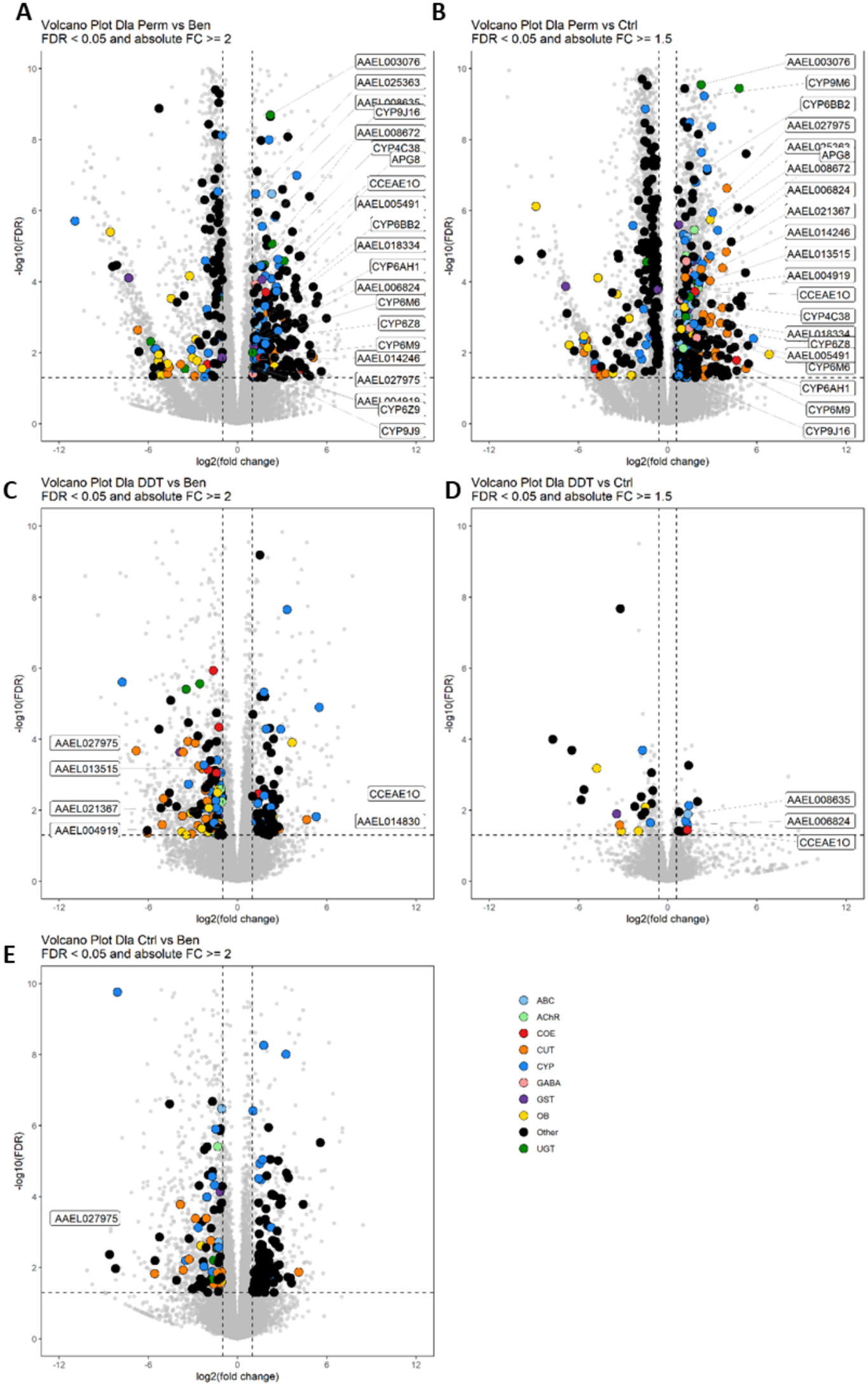
Differential gene expression across permethrin/DDT and control conditions in *Aedes aegypti*: *significantly regulated genes (FDR < 0.05) with fold-change thresholds of ≥2 or ≥1.5*.Volcano plots showing the expression profile for comparisons (A) Dla.Per vs Ben-S; (B) Dla.Per vs Dla.Ctrl; (C) Dla.DDT vs Ben-S; (D) Dla.DDT vs Dla.Ctrl; (E) Dla.Ctrl vs Ben-S

Genes involved in phase II of metabolism were also prominently represented. Several UDP-glucosyltransferases, including AAEL005903, AAEL003076, AAEL014246 and AAEL026670, showed substantial fold changes in R-C and marked increases in read counts following exposure. AAEL005903, in particular, exhibited high fold changes in both R-S (8.6) and R-C (9.2), supporting a role in conjugation and elimination of permethrin or its metabolites. GSTE6, encoding a glutathione S-transferase, and multiple aldo-keto reductases also showed moderate but consistent overexpression in resistant mosquitoes.

Several ABC transporters and multidrug resistance-associated proteins, including AAEL008635, AAEL018334, AAEL019463 and AAEL005043, were predominantly differentially expressed in R-C (Fig.2B), with fold changes reaching up to 7.5 and high expression levels in exposed resistant mosquitoes, suggesting enhanced efflux capacity as an additional resistance mechanism. Other metabolic and stress-related genes, such as CCEAE1O (carboxylesterase), alpha-amylase (AMY1), alpha-crystallins, and enzymes involved in central metabolism (including phosphoenolpyruvate carboxykinase and phosphoglycerate kinase), were also differentially expressed, indicating broader physiological adjustments associated with resistance.

Finally, a subset of genes was differentially expressed exclusively in the R-S contrast, consisting mainly of cytochrome P450s such as CYP9J17, CYP4H29, CYP9J9 and CYP6Z9, with fold changes generally between 2.1 and 3.6. These genes showed elevated basal expression in resistant mosquitoes relative to the susceptible strain but were not further induced by exposure, suggesting a constitutive resistance signature.

### Differentially expressed genes associated with DDT

Differential expression analysis for DDT resistance identified several genes showing significant transcriptional changes across the three contrasts (R-S, C-S and R-C). Only one gene, AAEL008602, encoding a zinc-finger protein, was differentially expressed in all three comparisons, with fold changes of 4.55 in R-S, 2.91 in C-S and 1.56 in R-C, and with transcript abundance increasing under DDT exposure where read counts exceeded 1,300.

A group of genes showed differential expression in both R-S and C-S but not in R-C. This included the carboxylic ester hydrolase AAEL000904 (FC = 2.59 in R-S and 2.30 in C-S), the carboxypeptidase AAEL020026 (FC = 2.84 and 2.65), and several cytochrome P450s such as AAEL014618 (FC = 10.06 and 11.11), AAEL014604 (FC = 9.12 and 12.47), CYP9J22 (AAEL014619) (FC = 3.78 and 3.19) and CYP6AL1 (AAEL008889) (FC = 2.56 and 3.00).

Three zinc-finger proteins (AAEL018020, AAEL024259, and AAEL026244) shared the same expression pattern, together with the immune-related lectin CTL25 (AAEL000556), all showing elevated read counts in DDT-exposed samples.

Some genes were differentially expressed in both R-S and R-C, but not in C-S, including the carboxylesterase CCEAE1O (AAEL004341) (Fig. 2C and 2D), which showed fold changes of 2.63 in R-S and 2.52 in R-C, accompanied by a marked increase in transcript abundance under DDT exposure, where read counts exceeded 2,400. Similarly, the cytochrome P450 CYP4J14 (AAEL013554), and the serine protease AAEL020470 were also differentially overexpressed, all showing increased transcript levels in DDT-exposed resistant mosquitoes.

A final set of genes was differentially expressed exclusively in the R-S contrast. This group included the cytochrome P450s CYP314A1 (AAEL010946) (FC = 3.44), CYP9J31 (AAEL002633) (FC = 2.81) and AAEL014830 (FC = 2.34), all exhibiting higher transcript abundance in resistant mosquitoes, with AAEL014830 reaching more than 2,100 reads in DDT-exposed samples. The sulfotransferase AAEL006344 (FC = 2.83), and the carboxylic ester hydrolase AAEL000546 (FC = 2.07) were also found to be expressed in R-S comparisons.

### Gene Ontology Enrichment Analysis

Gene Ontology (GO) enrichment analysis was performed on differentially expressed gene sets derived from five transcriptomic contrasts: unexposed control mosquitoes versus the susceptible Benin strain (Ctrl vs. Ben.Sus; n = 426), DDT-exposed resistant mosquitoes versus Benin (DDT vs. Ben.Sus; n = 385), permethrin-exposed resistant mosquitoes versus Benin (Per vs. Ben.Sus; n = 1399), permethrin-exposed resistant mosquitoes versus unexposed controls (Per vs. Ctrl; n = 2631), and DDT-exposed resistant mosquitoes versus unexposed controls (DDT vs. Ctrl; n = 76). GO terms with a false discovery rate (FDR) < 0.05 were retained and categorized under Biological Process (BP), Molecular Function (MF), and Cellular Component (CC). A comparative dot plot of the top enriched terms across contrasts is presented in Figure 3.

**Figure 3.**
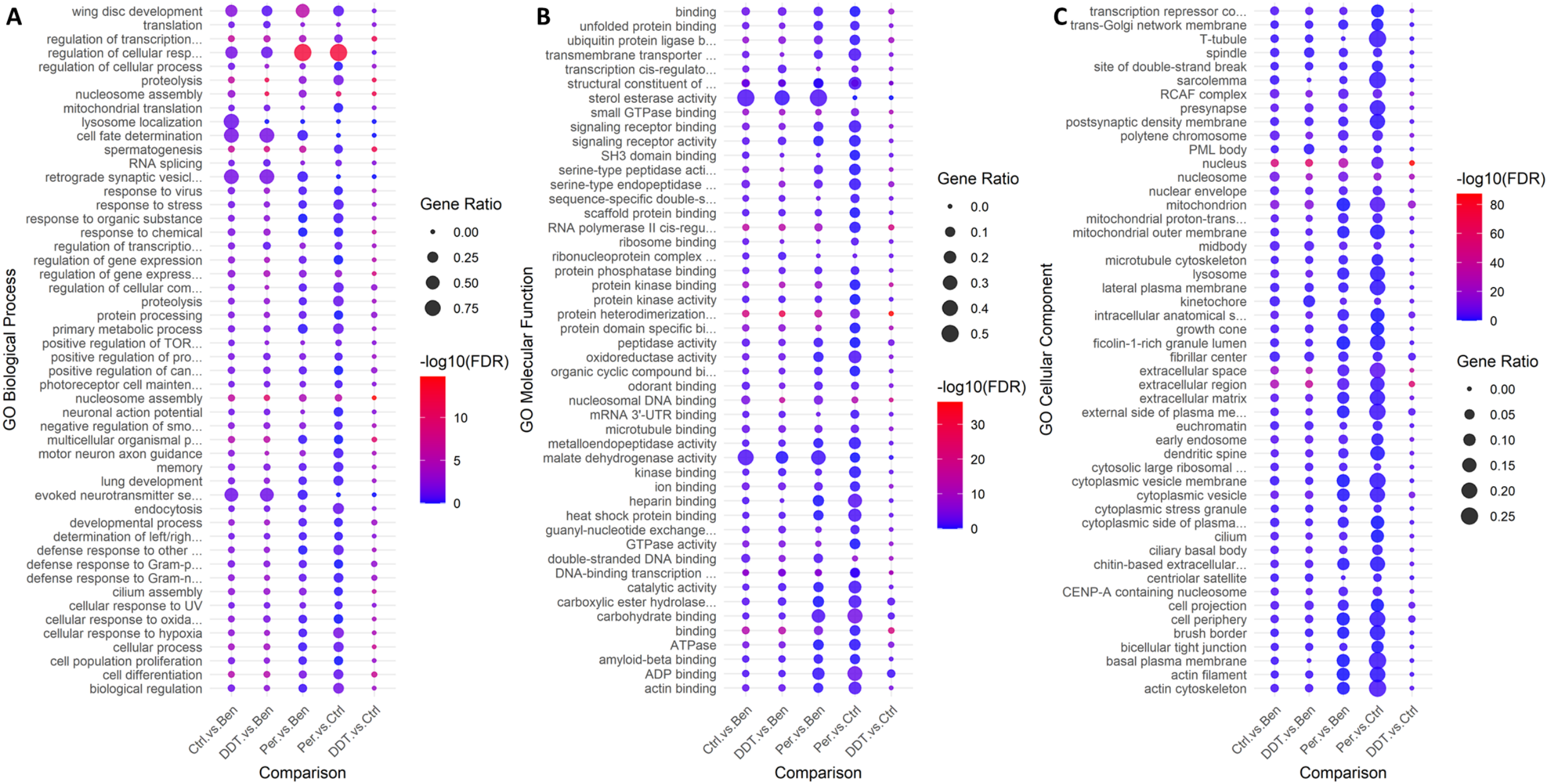
Gene Ontology enrichment across transcriptomic contrasts associated with insecticide resistance. *Comparative dot plot showing the top 50 significantly enriched Gene Ontology (GO) terms (FDR < 0.05) across three differential gene expression comparisons: (i) unexposed control mosquitoes vs. susceptible Benin strain (Ctrl vs. Ben-Sus), (ii) DDT-exposed resistant mosquitoes vs. susceptible Benin strain (DDT vs. Ben-Sus), (iii) permethrin-exposed resistant mosquitoes vs. susceptible Benin strain (Per vs. Ben-Sus), (iv) permethrin-exposed resistant mosquitoes vs. unexposed controls (Per vs. Ctrl), and (v) DDT-exposed resistant mosquitoes vs. unexposed controls (DDT vs. Ctrl). Dot size represents the number of genes associated with each GO term, and color intensity indicates the -log10 FDR significance. GO terms are categorized into three domains: (A) Biological Process (BP), (B) Molecular Function (MF), and (C) Cellular Component (CC). Shared and unique enrichments illustrate domain-specific functional responses, with detoxification, signal transduction, and cuticle development prominently represented*.

Within the BP domain, the most significantly enriched terms included regulation of cellular respiration (fold enrichment = 7.084, FDR = 1.35×10^-^¹³) and wing disc development (3.642, FDR = 2.47×10^-^⁶). Additional processes such as response to chemical, response to stress, and response to virus also showed enrichment (FDR < 0.05, fold enrichment < 2), suggesting the activation of defence and signalling pathways potentially relevant to insecticide resistance mechanisms.

In the MF category, functions with strong enrichment included sterol esterase activity (fold enrichment = 3.764, FDR = 3.43×10^-^²), indicative of altered lipid metabolism. Other significant terms, despite lower enrichment, were carbohydrate binding (1.843, FDR = 3.17×10^-^²), malate dehydrogenase activity (2.258, FDR = 0.137), ADP binding (1.400, FDR = 0.266), and heparin binding (1.050, FDR = 0.823), which may reflect shifts in energy metabolism and molecular recognition processes.

In the CC domain, no terms exceeded two-fold enrichment at the given significance threshold. Nonetheless, top-ranked components included mitochondrion (0.950, FDR = 0.892), ficolin-1-rich granule lumen (0.941, FDR = 1.000), cell periphery (0.896, FDR = 0.872), actin filament (0.869, FDR = 0.840), and basal plasma membrane (0.869, FDR = 0.840), potentially implicating structural adaptations in resistant phenotypes.

#### Differential alternative splicing associated with insecticide exposure and resistance

Analysis of alternative splicing identified 22 genes exhibiting differential isoform usage across the various pairwise comparisons (S2 Table). The majority of these splicing events were detected in comparisons between resistant or insecticide-exposed populations and the susceptible strain, and were frequently associated with an overall reduction in transcript abundance in resistant mosquitoes relative to susceptible individuals.

In comparisons involving DDT exposure versus susceptibility (Dla.DDT vs Ben.Sus), several genes showed moderate splice index values (approximately 0.26-0.28), including AAEL000843 (carbonic anhydrase 2), AAEL002307 (leucine-rich repeat-containing protein 4B), and AAEL009802 (cuticle protein). For AAEL000843 and AAEL009802, the transcripts driving the splice index were less abundant in resistant mosquitoes than in the susceptible strain, indicating that alternative splicing occurred in the context of reduced transcript abundance. In contrast, AAEL002307 showed higher read counts in control and insecticide-exposed populations relative to the susceptible strain, demonstrating that alternative splicing for this gene occurred alongside transcriptional up-regulation.

More pronounced alternative splicing was observed in comparisons involving permethrin exposure (Dla.Per vs Ben.Sus), where several genes exhibited high splice index values. The strongest signal was detected for AAEL012148 (splice index = 0.67), followed by AAEL026266 (splice index = 0.55) and AAEL014515, encoding the zinc metalloproteinase nas-14. In these cases, the transcripts driving the splicing signal generally showed lower read counts in permethrin-exposed mosquitoes compared to susceptible individuals, suggesting coordinated down-regulation and isoform switching in the resistant population.

However, not all alternatively spliced genes followed this pattern. Several genes exhibited alternative splicing despite equal or higher transcript abundance in resistant mosquitoes. Notably, AAEL029005, encoding a cuticle protein, showed alternative splicing in the Dla.Per vs Ben.Sus comparison (splice index = 0.26) while displaying markedly higher read counts in permethrin-exposed mosquitoes than in the susceptible strain. Similarly, AAEL002307 again showed increased transcript abundance in resistant and exposed populations across multiple comparisons, indicating that isoform switching can also occur in the context of gene up-regulation.

Comparisons between permethrin-exposed and control mosquitoes (Dla.Per vs Dla.Ctrl) further revealed alternative splicing in genes such as AAEL012148, AAEL026266, AAEL014515, and AAEL024532, encoding the Toll-like receptor Tollo. For most of these genes, the transcripts driving the splice index were reduced or absent in resistant mosquitoes, consistent with the general trend of decreased transcript abundance accompanying alternative splicing.

### SNP landscape of detoxification and resistance genes in *Aedes aegypti*

Our SNP screening did not detect any of the canonical target-site resistance mutations previously described in *Aedes aegypti*, such as the *kdr* substitutions at positions 1016, 1534, or 410 in the voltage-gated sodium channel (VGSC). The absence of these mutations from our RNA-seq dataset does not establish their absence from the study population as, the identification of variants from transcriptomic data depends on gene expression levels, sequencing coverage and variant-calling criteria. Instead, the genome-wide association patterns illustrated in Figure 4 point to clear and biologically coherent signatures of metabolic selection associated with permethrin and DDT exposure.

**Figure 4.**
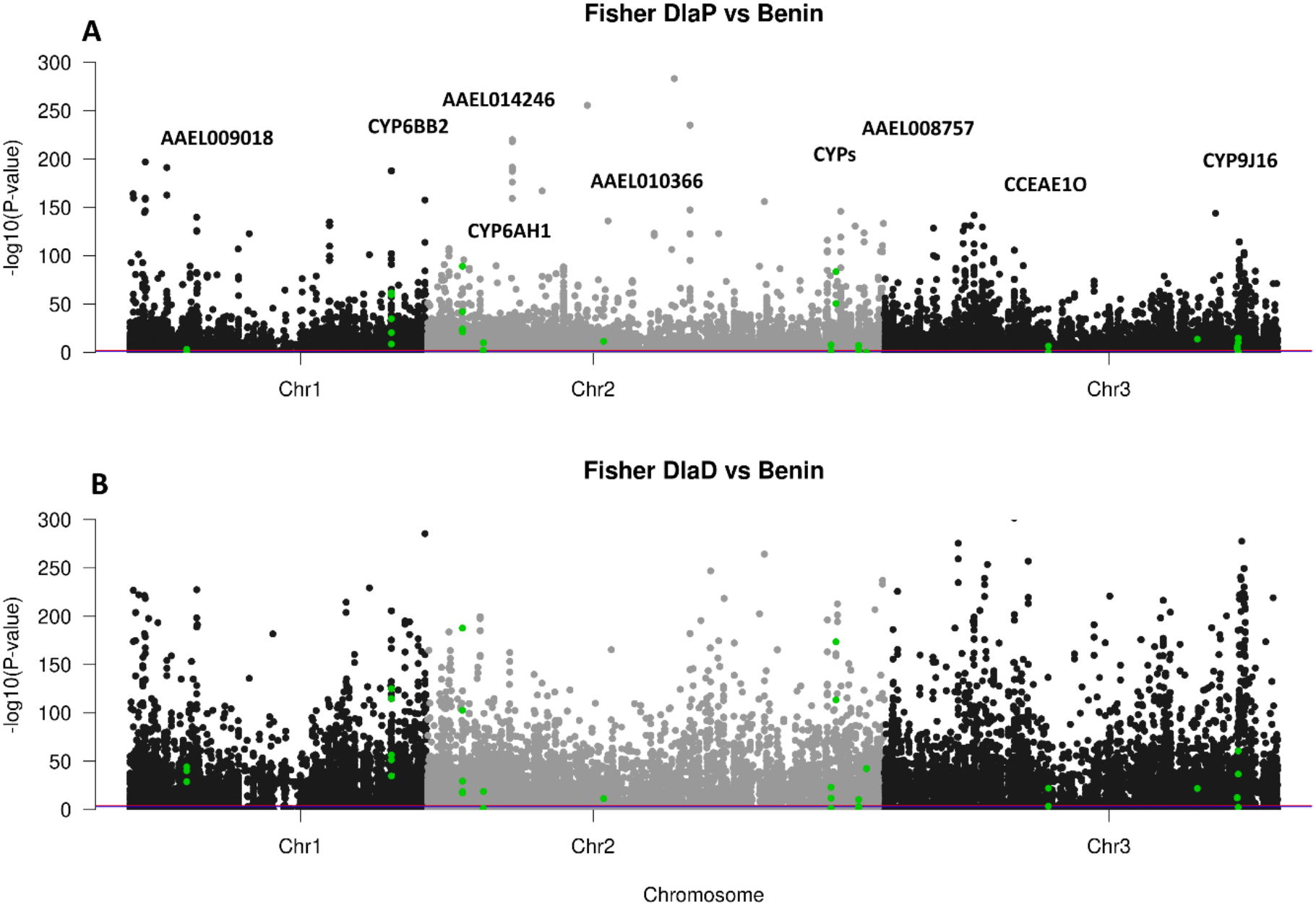
Manhattan plots highlighting significant SNPs in overexpressed detoxification genes in *Aedes aegypti* resistant populations. *Manhattan plots showing genome-wide SNP association results for Ae. aegypti populations exposed to permethrin (A) and DDT (B), compared to the susceptible Benin strain. The x-axis represents chromosomal positions across Chr1, Chr2, and Chr3, while the y-axis shows the -log₁₀ (p-value) of SNP associations. Green points indicate significant SNPs located within candidate detoxification genes that are among the most overexpressed in resistant populations*.

In both comparisons (DlaPer vs. Ben.Sus and Dla.DDT vs. Ben.Sus), the Manhattan plots reveal dense SNP distributions across all three chromosomes, with several high-significance peaks mapping to detoxification-related loci. On chromosome 1, the strongest signals appear near AAEL009018 and CYP6BB2, two loci carrying multiple missense mutations enriched in resistant populations. Several CYP6BB2 variants, Thr9Ala, Ala229Thr, Ile498Met, and Ile507Val were nearly fixed in resistant mosquitoes (87-100%), while remaining at low frequency (< 25%) in the susceptible Benin strain (Figure 5). Missense mutations in AAEL009018 (Gly333Arg, Lys347Arg, and Glu337Asp) also displayed marked shifts, increasing with DDT exposure but decreasing in permethrin-resistant mosquitoes, suggesting insecticide-specific selection dynamics.

**Figure 5.**
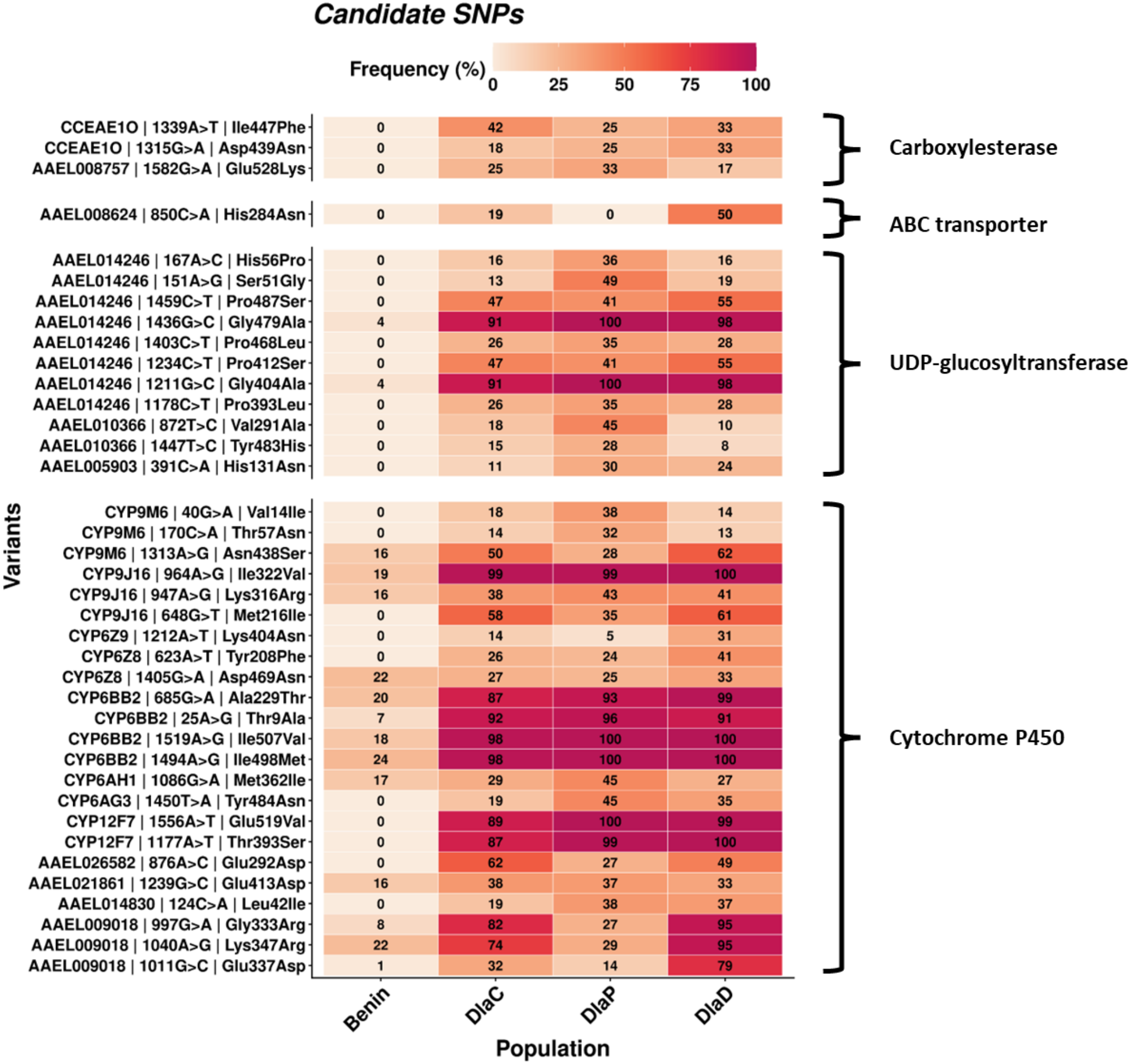
Heatmap of SNP frequencies in detoxification and target site genes of *Aedes aegypti* across susceptible and resistant populations. *The heatmap shows the allele frequencies of candidate SNPs in the susceptible laboratory strain Benin, control unexposed mosquitoes from Douala (Dla.Ctrl), and resistant mosquitoes exposed to permethrin (Dla.Per) or DDT (Dla.DDT). Each row corresponds to a SNP and each column to a population. Colors range from light pink (0%) to dark red (100%), indicating increasing allele frequency*.

Significant signals also mapped to chromosome 2, particularly around the UDP-glucosyltransferases AAEL014246 and AAEL010366, which showed some of the most pronounced allele-frequency enrichments in resistant populations. UGT variants such as Gly479Ala-AAEL014246 and Gly404Ala-AAEL014246 were substantially elevated in both Dla.Per and Dla.DDT relative to Benin susceptible strain. Additional chromosome-2 candidates include several cytochrome P450 genes such as CYP6AH1, CYP9M6, CYP6Z8, CYP6Z9, and CYP12F7, with only CYP12F7 variants (Glu519Val and Thr393Ser) exhibiting consistently high frequencies across resistant groups, approaching fixation.

Further significant associations are found on chromosome 3, where the ABC transporter AAEL008624 carries the missense variant His284Asn, which was notably enriched in DDT-resistant mosquitoes. Additional peaks correspond to the carboxylesterase CCEAE1O, with variants such as Ile447Phe and Asp439Asn showing moderate frequencies in resistant groups (25-42%). In the same region, the cytochrome P450 CYP9J16 harboured a high-frequency missense variant (Ile322Val), with allele levels approaching fixation in both permethrin- and DDT-resistant populations, consistent with its strong significance in the Fisher exact test.

## Discussion

Insecticide resistance has become a major challenge for arbovirus control worldwide (25–27), with both target-site mutations and metabolic detoxification mechanisms widely reported (9, 16, 28). In Cameroon and more broadly in Africa, resistance to commonly used insecticides such as pyrethroids and DDT has already been documented, and synergist assays have suggested an important role for cytochrome P450-mediated detoxification (9, 22, 24, 26, 29). However, current knowledge of the underlying molecular mechanisms remains largely based on targeted analyses of a limited number of candidate genes, with little understanding of genome-wide transcriptional responses in African populations. This gap is particularly important as resistance mechanisms can vary geographically and may involve complex combinations of metabolic, structural, and regulatory adaptations. In this context, the present study provides the first comprehensive transcriptome-wide analysis of insecticide resistance in *Ae. aegypti* from Cameroon, combining differential gene expression, variant detection, and alternative splicing analyses to identify key molecular drivers of resistance to permethrin and DDT.

### Metabolic resistance in Aedes. aegypti in Douala involves multiple detoxification gene families

Analysis of the differential expression of genes associated with resistance suggests that resistance in Douala *Ae. aegypti* populations is due to multiple gene families, including cytochrome P450, carboxylesterases, glutathione-S-transferases, ABC transporters, glycosyltransferases, and serine hydroxymethyltransferases. This observation confirms previous results which suggested that the partial recovery of susceptibility to insecticides in *Aedes* after pre-exposure to PBO may be due to the involvement of other detoxification enzymes in addition to P450s, or other resistance mechanisms (22, 26, 30, 31).

Several cytochrome P450 genes belonging to CYP9, CYP6 and CYP4 families were overexpressed. Among them CYP9M6 and CYP6BB2, which have been repeatedly associated with pyrethroid-resistant *Ae. aegypti* populations worldwide (16, 21, 32, 33). These genes are known to contribute to insecticide metabolism, supporting their role in resistance. However, other P450s previously reported to metabolise permethrin, such as CYP9J28 (34), were downregulated in this study, highlighting that the contribution of individual P450s can vary depending on the population and exposure history.

Importantly, our results indicate that metabolic resistance cannot be attributed to P450 activity alone but rather involves a broader network of detoxification pathways. Several UDP glucosyltransferases (UGTs) were consistently overexpressed, particularly in exposed resistant mosquitoes, suggesting a possible role in the conjugation and elimination of permethrin or its metabolites. UGTs enhance xenobiotic solubility and facilitate excretion, and their role in insecticide resistance is increasingly recognised across insect species (35, 36). Glutathione-S transferases were less prominently represented, with only GSTE6 showing moderate overexpression. Although this signal was limited, GSTs are well known to contribute to detoxification and protection against oxidative stress induced by insecticide exposure, particularly for DDT and pyrethroids (37, 38). This suggests that GSTs may play a complementary rather than dominant role in this population. In addition, the overexpression of aldo keto reductases points to a potential role in cellular detoxification and redox homeostasis. These enzymes are involved in the detoxification of reactive intermediates and in protecting cells against oxidative damage generated by xenobiotic exposure (39). Their upregulation highlights the importance of oxidative stress management as an additional component of the resistance phenotype.

Similarly, only one carboxylesterase (CCEAE1O) was overexpressed, indicating a comparatively modest contribution of this enzyme family. While carboxylesterases have been widely implicated in resistance through hydrolysis and sequestration mechanisms (20, 40, 41). Their limited representation here suggests that they are not a major driver of permethrin resistance in this population.

### ABC transporters are induced by insecticide exposure

Several ABC transporters were found to be overexpressed, including AAEL008635, AAEL005491, AAEL018334, AAEL019463, and AAEL008672, belonging to different subfamilies such as ABCH and ABCG. Notably, their expression was predominantly associated with comparisons involving exposed resistant mosquitoes, indicating that their upregulation is largely induced by insecticide exposure rather than purely constitutive. This pattern suggests that ABC transporters contribute to the dynamic transcriptional response activated upon permethrin exposure. The ABCH subfamily, to which AAEL005491 belongs, has been associated with rapid responses at insecticide entry points, such as mosquito appendages, facilitating the activation of downstream detoxification pathways (42). In contrast, members of the ABCG subfamily, including AAEL008635 and AAEL008672, are likely involved in the active efflux of insecticides and their metabolites, thereby reducing intracellular toxicity. In addition, these transporters may participate in lipid transport processes that influence cuticle composition, potentially limiting insecticide penetration (43). The expression profile observed in this study suggests that ABC transporters function as an inducible defence system, complementing constitutively expressed detoxification enzymes such as cytochrome P450s. This coordinated response likely enhances resistance by combining metabolic detoxification with efficient elimination of toxic compounds. The involvement of ABC transporters in insecticide resistance is consistent with previous studies demonstrating their role in xenobiotic transport and resistance phenotypes across multiple insect species (15, 44, 45).

Other genes such as: Serine hydroxymethyltransferases were also overexpressed in permethrin resistant mosquito. AAEL002510, this serine hydroxymethyltransferase gene has been identified to play a crucial role in *Ae. aegypti* and *An. gambiae* midgut physiology, especially in blood-meal digestion and reproduction (46–48). It ensures efficient nutrient extraction from blood meals, directly influencing mosquito fertility. Therefore, this gene can be considered a potential molecular target for mosquito population control, as it could reduce mosquito populations and limit their vector capacity.

### Cuticle-mediated resistance plays a major complementary role in permethrin resistance

In addition to metabolic detoxification, our results provide strong evidence for a significant contribution of cuticle-mediated resistance in *Ae. aegypti* from Douala. Several cuticular protein genes were consistently overexpressed, particularly in comparisons involving exposed resistant mosquitoes, indicating that their regulation is largely induced by insecticide exposure rather than constitutive. This pattern suggests that cuticular modifications are part of a dynamic response activated upon contact with permethrin. Notably, the transcript abundance of AAEL013515 was exceptionally high in resistant mosquitoes following exposure, reaching expression levels far exceeding those of most other differentially expressed genes. Such high transcriptional investment suggests a major functional role, likely linked to structural modifications of the cuticle. The enrichment of multiple cuticle-associated genes with strong expression changes further supports the hypothesis of cuticle remodelling as a key resistance mechanism, potentially reducing insecticide penetration and delaying its diffusion to internal target sites. Importantly, the predominance of cuticle genes in the resistant versus control comparison (R-C) indicates that these changes are amplified upon exposure, suggesting a synergistic interaction between structural and metabolic resistance mechanisms. By slowing insecticide uptake, the cuticle may provide additional time for detoxification enzymes to metabolise or eliminate toxic compounds, thereby increasing overall resistance efficiency.

These findings are consistent with previous work demonstrating that cuticle thickening and changes in cuticular hydrocarbon composition can significantly reduce insecticide penetration in mosquitoes (49, 50). More recent transcriptomic studies in *Ae. aegypti* and *Anopheles* species have similarly reported the overexpression of cuticle protein genes in resistant populations, highlighting the importance of this mechanism as a complement to metabolic resistance (28, 51, 52).

### Genes associated with DDT exposure and resistance

Despite the high level of DDT resistance previously reported in Douala populations (16.8% mortality) (26), relatively few genes were differentially expressed between DDT-exposed and unexposed mosquitoes, and only a limited number of GSTs were differentially expressed. However, because the Benin reference strain was itself resistant to DDT (65% mortality), genes (including GSTs) contributing to DDT resistance in both populations may not appear in the R-S and C-S contrasts, and our data cannot exclude a role for GSTs. Our results indicate that DDT resistance could involve both inducible and constitutive transcriptional responses across multiple gene families. Several cytochrome P450 genes were significantly overexpressed in both exposed and unexposed resistant mosquitoes relative to the susceptible strain (R-S and C-S), while no significant difference was observed between exposed and unexposed resistant mosquitoes (R-C). This pattern suggests a constitutive component of resistance, providing a baseline level of protection that may be further enhanced upon exposure. Several cytochrome P450s (such as AAEL014618, AAEL014604, CYP9J22 and CYP6AL1) were strongly upregulated in both resistant and unexposed mosquitoes (R-S and C-S), but not in R-C consistent with a constitutive component of resistance. Notably, AAEL014604 was also strongly overexpressed in the permethrin contrasts (Table 1), which may indicate a shared role in pyrethroid-DDT cross-resistance. In contrast, genes such as the carboxylesterase CCEAE1O and CYP4J14 were overexpressed in resistant mosquitoes relative to both unexposed controls and exposed susceptible (R-S and R-C). This pattern indicates that these genes are primarily induced by DDT exposure, rather than constitutively overexpressed, consistent with their role in acute detoxification or stress responses (53). We also observed differential expression of zinc finger proteins and stress-related genes, indicating broader transcriptional and physiological responses to insecticide exposure. These genes may contribute to regulatory networks and stress signalling pathways that indirectly support survival under chemical stress (54). Overall, these findings underscore the challenge of assigning insecticide-specific mechanisms in multi-resistant field populations.

### Genetic variation supports strong selection on detoxification genes

In addition to transcriptional changes, our analysis identified multiple near-fixed non-synonymous (missense) mutations in detoxification genes, suggesting that these loci have been subjected to strong positive selection. Such mutations may alter the structure or catalytic properties of detoxification enzymes, thereby enhancing the ability of resistant mosquitoes to metabolise or tolerate insecticides. The high frequency of these variants further indicates that they may confer a significant fitness advantage under sustained insecticide pressure. Similarly, studies combining transcriptomic and targeted sequencing have shown that detoxification genes such as *CYP6BB2, CYP12F7 and AAEL009018* carrying resistance-associated nonsynonymous mutations are frequently located within genomic regions under selection (28, 55). Interestingly, the M362I point mutation affecting CYP6AH1 previously associated with propoxur and imidacloprid resistance (55, 56) was also detected in this study. These findings underscore the potential of these genes as key candidates for future functional validation.

Importantly, our RNA-seq-based variant screen did not retain variants in the voltage-gated sodium channel (VGSC). However, this finding should not be interpreted as evidence of an absence of *kdr* alleles in the population, as individual genotyping of G0 mosquitoes from the same 2017 sampling revealed the presence of the F1534C mutation, with an allele frequency of 33.3% (Yougang *et al.*, 2020a). Its detection confirms that target-site resistance-associated variation was already present in the Douala population at the time of sampling. Together with the transcriptomic signatures identified in the present study, these findings suggest that both target-site and non-target-site mechanisms may have contributed to the observed resistance phenotype in 2017. The discrepancy is most likely explained by methodological differences between the two approaches. Targeted genomic genotyping interrogates individual mosquitoes directly, whereas RNA-seq-based SNP detection depends on transcript abundance, sequencing coverage and the expression level of the VGSC gene in the pooled samples. As a result, VGSC variants may not have been retained if they did not meet the coverage and filtering criteria applied in this study.

More recent data from Cameroon further support the involvement of target-site resistance. Keumeni *et al.* (2025) reported V1016I, F1534C and V410L mutations in *Ae. aegypti* populations, with evidence of their association with pyrethroid-resistance phenotypes. Taken together, these findings highlight the coexistence of target-site and metabolic resistance mechanisms in Cameroonian *Ae. aegypti* populations.

### Alternative splicing as a potential regulatory mechanism of insecticide resistance in Aedes aegypti

Differential alternative splicing analysis revealed substantial isoform variation associated with insecticide exposure and resistance in *Aedes aegypti*. A total of 22 genes exhibited differential isoform usage across comparisons, with most events detected between resistant exposed populations and the susceptible strain. Splicing signals were more pronounced following permethrin exposure than DDT, suggesting a stronger isoform-level response to permethrin. Several genes (such as AAEL012148, AAEL026266, and AAEL014515) showed high splice index values in permethrin comparisons, with the corresponding transcripts generally less abundant in resistant mosquitoes, consistent with coordinated isoform switching and reduced expression. However, alternative splicing was not uniformly associated with down regulation. Some genes exhibited isoform switching together with increased transcript abundance. Notably, the cuticle protein gene AAEL029005 displayed both elevated expression and alternative splicing in permethrin exposed mosquitoes relative to the susceptible strain, supporting a potential role for cuticle-associated mechanisms in resistance. Such changes are consistent with evidence that cuticle remodeling contributes to reduced insecticide penetration (49, 57). Similarly, AAEL002307, encoding a leucine-rich repeat-containing protein, was repeatedly detected across multiple comparisons and showed increased transcript abundance in resistant and exposed populations alongside alternative splicing. Given the established roles of leucine-rich repeat proteins in signalling and stress responses, these patterns suggest dynamic isoform regulation under insecticide pressure (54).

### Study limitations

This study has some limitations that should be considered when interpreting the results. First, the mosquitoes analysed were collected in Douala in 2017; therefore, the transcriptomic profiles represent a historical snapshot of the population and may not reflect the current insecticide-resistance status of *Ae. aegypti* in this locality. Second, the Benin laboratory strain used as the susceptible comparator was itself resistant to DDT (mortality rate of 65 %), which partially confounds contrasts involving DDT (particularly R-S and C-S) and limits the ability to isolate DDT-specific transcriptional responses. Third, variant calling based on RNA-seq data, particularly with limited biological replication, is less reliable for characterizing genomic variation than approaches based on genomic DNA. Further work using contemporary collections, individual genomic genotyping and functional assays is therefore needed to confirm these findings

## Conclusion

This study investigated the genetic basis of insecticide resistance in *Ae. aegypti*, one of the major arbovirus vectors in Cameroon. Our findings revealed that populations from Douala exhibit complex and multi-layered resistance mechanisms, combining metabolic detoxification, transcriptional plasticity, alternative splicing, and potential structural adaptations such as cuticle modification. The results highlight the coexistence of inducible and constitutive responses, as well as isoform-level regulation, underscoring the dynamic nature of resistance in this population. However, further functional studies are required to validate the specific roles of the candidate genes and molecular pathways identified, and to determine their direct contribution to resistance phenotypes. These findings emphasise the importance of integrating molecular surveillance and functional genomics into vector control strategies to improve the monitoring and management of insecticide resistance in Cameroon.

## Materials and method

### Study sites and origin of the mosquito specimens

The present study used previously collected and archived *Aedes aegypti* specimens available in the mosquito collection bank of the Centre for Research in Infectious Diseases (CRID), Cameroon. These specimens originated from immature stages (larvae and pupae) collected in March 2017 from approximately 20 larval habitats across different neighbourhoods of Douala (04°03′N; 09°42′E), as part of previous entomological investigations. Detailed characteristics of the collection sites had been described by Tedjou et al. (58). The resistance profile of this population to several insecticides, including 0.25% permethrin and 4% DDT, was previously established according to WHO guidelines, as reported in earlier studies (26). Mortality rates were 2.56% after exposure to 0.25% permethrin and 16.8% after exposure to 4% DDT. For the present study, previously archived mosquito specimens, including mosquitoes that survived insecticide exposure and unexposed controls, were retrieved from the CRID collection. These specimens had been preserved in RNAlater (Thermo Fisher Scientific) and stored at -80°C until RNA extraction for transcriptomic analysis.The Benin laboratory strain used as reference was fully susceptible to pyrethroids and carbamates but showed partial susceptibility to DDT (mortality rate of 65%) which limited the interpretation of DDT-specific contrasts.

### RNA extraction, library preparation and sequencing

For this experiment, four groups of mosquitoes were used: unexposed controls (Dla.Ctrl), permethrin-exposed survivors (Dla.Per), DDT-exposed survivors (Dla.DDT) and the Benin laboratory reference strain (Ben.Sus). Initially, six biological replicates (pools of five mosquitoes) were prepared for each group. Pools that did not pass the quality control carried out at the sequencing centre were excluded before sequencing, which explains the unequal numbers of replicates: six pools for Ben.Sus, six for Dla.Ctrl, three for Dla.DDT and two for Dla.Per. RNA was extracted using the PicoPure RNA Isolation Kit (Arcturus1 Picopure RNA Extraction Kit Life Technologies, California, USA), following the manufacturer’s recommendations. RNA concentration and purity were initially assessed using a “NanoDrop Lite” spectrophotometer (Thermo Scientific Inc., Wilmington, USA) and RNA integrity (RIN) and fragment quality were subsequently assessed using a TapeStation system (Agilent Technologies, Inc., Santa Clara, United States) to ensure suitability for library preparation.

Library preparation, sequencing, and initial data quality control were carried out by the Centre for Genomic Research (CGR), University of Liverpool, UK. Extracted RNA was rRNA-depleted using the Ribo-Zero low input kit for Human/Mouse/Rat (Illumina, San Diego, USA), according to the manufacturer’s protocols. The pool of libraries was sequenced on one lane of the Illumina NovaSeq 6000 platform using S4 chemistry (Illumina, San Diego, CA, USA) at 2 *×* 150 bp paired-end sequencing.

### RNAseq data preprocessing and quality checking

The raw FASTQ files were trimmed to remove Illumina adapter sequences using Cutadapt v1.2.1 (59). Adapter trimming was applied to the 3′ end of reads when a match of at least 3 bp to the adapter sequence was detected. Reads were subsequently quality-trimmed using Sickle v1.200, with a minimum sliding-window quality score of 20. Reads shorter than 15 bp after trimming were discarded from further analyses. High-quality sequences were mapped to the *Ae. aegypti* genome sequence AaegL5.3 (VectorBase release 66, 2023-NOV-28) that includes 19804 genes (14718 protein coding genes, 4704 ncRNA genes and 382 pseudogenes) available from vector base using HiSat2 with the default parameters. To deal with multi-mapping, which leads to an underestimation of the number of reads, we have split equally the number of multi-mapped reads (60). Read statistics were generated using MultiQC (61).

### Differential expression and variant analysis

Differential gene expression analysis was performed using the DESeq2 R package (62), following the workflow previously described in Tepa et al. (2026). Genes were considered differentially expressed using an FDR-adjusted P-value < 0.05 and absolute fold-change thresholds of ≥ 2 for R-S and C-S comparisons and ≥ 1.5 for the R-C comparison. Data visualisation included volcano plots, principal component analysis (PCA) to assess biological replicate clustering and treatment effects, and enrichment analyses based on hypergeometric/Fisher’s exact tests with Benjamini-Hochberg correction for multiple testing.

In the various comparisons, R refers to exposed survivors (Dla.Per or Dla.DDT), C to unexposed Douala controls (Dla.Ctrl) and S to the Benin reference strain (Ben.Sus). The R-S and C-S contrasts therefore compare exposed and unexposed Douala mosquitoes versus the reference strain (and include differences in genetic background) respectively, whereas R-C compares exposed versus unexposed Douala mosquitoes.

Single nucleotide polymorphism (SNP) analysis was performed by comparing each sample with the *Aedes aegypti* reference genome (AaegL5.3) using Samtools mpileup and VarScan 2 (63), following the workflow described in Tepa et al.(36). Functional effects of the identified variants were predicted using snpEff. Population-level differentiation was assessed using Fisher’s exact test, and the genome-wide distribution of statistically associated SNPs was visualised in a Manhattan plot. Candidate SNPs displayed in the heatmap were selected through a multi-step filtering procedure aimed at retaining variants with potential relevance to insecticide resistance. This approach prioritised SNPs whose allele frequency in control unexposed (Dla.Ctrl) was higher than in the susceptible Benin strain while Benin remained below 25%, and for which at least one resistant population (Dla.Per or Dla.DDT) exhibited a frequency exceeding 25%. Only variants supported by a minimum read depth of more than 30× and showing significant divergence from Benin (p < 0.05 in Dla.Per or Dla.DDT) were retained. To focus on functionally meaningful mutations, we restricted the dataset to protein-altering variants annotated as missense variants or missense variants & splice region variants. Finally, SNPs were limited to gene families previously implicated in insecticide response, including Carboxylesterases, ABC transporters, UDP-glucosyltransferases, Cytochrome P450s, GABA receptors, and Voltage-gated sodium channels.

### Analysis of alternative splicing

Alternative splicing was analysed using a splice-index-based approach adapted (64). This method quantifies condition-specific changes in transcript usage by comparing the relative contribution of individual transcripts to the total expression of their parent gene. Normalised transcript-level read counts were used as input. Transcripts that could not be unambiguously assigned to annotated genes were excluded, and only genes represented by at least two transcripts were retained for analysis. For each gene and condition, transcript usage was expressed as the proportion of total gene expression accounted for by each transcript, enabling comparisons independent of overall gene expression levels. Differential alternative splicing between conditions was assessed using pairwise comparisons of transcript usage. For each gene, a splice index was calculated as the largest change in transcript usage observed among its transcripts between two conditions. Genes with a splice index of at least 0.25 were considered to exhibit substantial differential alternative splicing (64).

## Supporting information

**S1 Table**. Summary of sequencing and alignment metrics across samples, including read depth, coverage, duplication rates, and alignment efficiency.

**S2 Table**. Differentially alternative spliced genes across comparisons

## Authors’ contributions

APY, BK and CSW conceived and designed the experiments. APY, AT, TAWB and BK carried out the data analyses. APY and AT wrote the paper. All authors read and approved final version of the manuscript.

## Availability of data and materials

The RNA-seq data from this study have been deposited in the European Nucleotide Archive with the primary accession code PRJEB130776. The other data supporting the findings are included in the article and its additional files. All scripts, parameter files, and the complete analysis pipeline used for DEGS analysis, SNP calling, diversity metrics, and association tests are available at [EasyRNAseq Repository] (https:/github.com/ArnaudTepa/EasyRNAseq) for full reproducibility. Further details are available from the authors upon request.

## Ethics approval and consent to participate

Not applicable

## Consent for publication

Not applicable.

